# Genome mining and pangenome analysis of the soil isolate *Streptomyces nigra* AA449 reveal a conserved species-wide metabolic repertoire and a strain-specific antiphage defense arsenal

**DOI:** 10.64898/2026.12.27.777035

**Authors:** Amit Maurya, Vishal Maurya, Rakesh Sharma

**Affiliations:** Council of Scientific and Industrial Research - Institute of Genomics and Integrative Biology, New Delhi- 110025, India; Academy of Scientific & Innovative Research (AcSIR), Ghaziabad- 201002, India

**Keywords:** *Streptomyces nigra*, comparative genomics, pangenome, biosynthetic gene clusters, antiphage defense systems, soil

## Abstract

**Background:** Biosynthetic gene cluster (BGC) diversity in *Streptomyces* has largely been inferred from genus-wide comparisons, which have consistently found it to be highly variable across species. Studies providing species-level resolution of such trends are rare, with variation in metabolic and defense repertoires studied in a single species in parallel.

**Results:** *Streptomyces nigra* AA449, a soil isolate, was assembled from hybrid long- and short-read data, yielding two contigs of lengths 7,875,254 bp and 77,854 bp (GC content 71.8%, 7,148 coding sequences). Digital DNA-DNA hybridization gave a d4 value of 75.3% against strain 452^T^, classifying it as *S. nigra.* The genome encodes 270 carbohydrate-active enzymes (CAZymes) from 103 families, mostly predicted to act on plant polysaccharides, as well as enzymes predicted to act on chitin, 24 BGCs, and 12 defense systems. Pangenome analysis with the other 39 *S. nigra* genomes revealed an open pangenome with 14,934 gene families, 59.7% of which are accessory. Mapping CAZymes, biosynthetic gene clusters (BGCs), and defense genes onto Panaroo gene families identified 72.4% CAZyme-associated and 50.1% BGC-associated gene families as core and soft-core. An opposite trend was observed for defense systems: no core prevalence was observed for any of the 72 subtypes, and 80.6% were found in fewer than 15% of genomes.

**Conclusion:** In *S. nigra,* the majority of CAZymes are conserved; the BGCs have a conserved backbone, whereas defense systems vary between strains, so these repertoires are retained differently. The conserved uncharacterized clusters are candidates for natural product discovery.

## Background

The phylum Actinomycetota (formerly Actinobacteria), comprising a group of high-G+C-content, Gram-positive bacteria found across diverse ecological niches, is one of the largest bacterial taxonomic units. *Streptomyces* is a filamentous, spore-forming group of bacteria and is the most abundant genus within the Actinomycetota phylum [1, 2]. The ability to form an extensive network of substrate and aerial mycelium, along with spore germination resulting in hyphal formation, showcases the complex morphological characteristics and multicellular development in *Streptomyces* that are atypical of most bacteria [3]. *Streptomyces* possess large linear genomes (7–10 Mb), which is one of the features of this group, as prokaryotes have less non-coding DNA, allowing them to possess a plethora of genes encoding proteins with diverse metabolic and extracellular functions [4]. The linear chromosome in *Streptomyces* is compartmentalized into a conserved core and variable arms, with housekeeping and other essential genes concentrated in the core and conditionally adaptive and species-specific genes present in the hypervariable chromosomal arms.

Bioactive compounds originating from bacteria are predominantly produced by *Streptomyces*, owing to its rich biosynthetic repertoire, which has been translated into products with significant societal impact[5]. Advancements in sequencing technologies have significantly reduced sequencing costs, enabling increased volumes of genome sequencing worldwide at greater depth, resulting in a deeper understanding of the genomes of such micro-organisms [6]. Biosynthetic gene clusters encoding such functionally diverse bioactive compounds with antimicrobial, antifungal, antioxidant, metal-ion sequestering, and antitumor properties have been discovered, along with many new classes of compounds and several cryptic biosynthetic gene clusters encoding entirely unknown compounds that might yield compounds of commercial and clinical value [7–9].

*Streptomyces* species generally exhibit an open pangenome, as observed in several comparative pangenome studies. The distribution of biosynthetic gene clusters has been extensively studied across different species of *Streptomyces*, where it has mostly been associated with the accessory part of the pangenome. A large fraction of genes are dispensable and are located in the subtelomeric region of the chromosome, which is primarily involved in secondary metabolism [10, 11]. Horizontally acquired genes show an overrepresentation of xenobiotic and secondary metabolism genes [12]. Similarly, certain biosynthetic gene cluster classes, such as polyketide, non-ribosomal peptide, and γ-butyrolactone, were less conserved across species than ectoine and certain terpene pathways, according to a comparative study spanning 213 *Streptomyces* genomes and 91 species [13]. *Streptomyces* are well adapted to thrive in lignocellulosic microbiomes due to their extensive carbohydrate-active enzyme machinery [14]. CAZyome-related biosynthetic gene clusters also vary among species according to their respective ecological niches, with certain families, such as CBM2 and CBM3, comparatively acquired through horizontal gene transfer [15].

Another accessory repertoire that has gained traction over the last few years is the defense systems in prokaryotes, which have gone beyond the standard restriction-modification and CRISPR-Cas in terms of classification to more than a hundred mechanistically distinct families, differing in distribution even among the close relatives [16, 17]. The pan-immune system study in *Escherichia coli* revealed a defense repertoire primarily in mobile genetic elements that are subject to horizontal gene transfer and integration into the chromosome at defined hotspots [18]. Similarities exist between defense systems and biosynthetic gene clusters in their dispensability for growth. Both contribute to the accessory part of the pangenome; both are often associated with mobile elements, and both encode products that mediate interactions with other organisms or foreign elements. Most comparative studies are based on genomes from different species, and sometimes a species is represented by a single strain within such large cohorts. Such studies usually measure genomic variation in a genus accumulated over millions of years as part of natural evolution. Species-level pangenome studies in *Streptomyces* have explored horizontal gene transfer events among members of two closely related species, showing that the shell part of the pangenome is more likely to undergo horizontal gene transfer, whereas the core and accessory genomes remain phylogenetically constrained [19]. Other studies have mostly delved into gene content rather than repertoire conservation.

*S. nigra* has recently been described from the rhizosphere soil of *Avicennia marina* in Fujian, China, where it was shown to produce cytotoxic diketopiperazines [20]. The species now has enough publicly available genomes for pangenome analysis. Here, we characterize *S. nigra* AA449, isolated from soil at the CSIR-IGIB campus in New Delhi. We describe its carbohydrate-active enzymes, plant growth-promoting traits, biosynthetic gene clusters, and anti-phage defense repertoire, and compare it against publicly available *S. nigra* genomes, revealing a unique conservation trend in its pangenome. We also report gene cluster families present in all *S. nigra* genomes with no characterized chemistry.

## Materials and Methods

### Sample Collection & Isolation

The soil samples were collected at a depth of 5-10 cm from the campus area of the CSIR-Institute of Genomics & Integrative Biology (IGIB), located at 28.554762°N, 77.273723°E, into sterile 50 mL Falcon tubes. The soil sample was serially diluted in sterile PBS, spread onto Actinomycete Isolation Agar (AIA), and incubated for 4 days at 30°C. Isolated colonies were re-streaked on a fresh AIA plate. The selected colony was maintained as a pure culture in glycerol stocks and stored at -80°C. The isolate was submitted to Microbial Type Culture Collection (MTCC) at CSIR – Institute of Microbial Technology (IMTECH), Chandigarh, India for general deposit.

### Genome Sequencing, Hybrid Assembly & Polishing

A single colony was inoculated into 5 mL of LB broth and incubated for 4 days at 30 °C. The cell mass was used for Genomic DNA isolation using the Qiagen DNeasy Pro Kit. The QC of isolated DNA was performed by running it on a 0.8% agarose gel and quantifying it on a Qubit Flex fluorometer using the 1X dsDNA HS assay (Invitrogen). The library was prepared using the Twist EF 2.0 kit, and sequencing was done using the 600 cycles kit, paired–end, 2 x 301 bp on NextSeq 2000. A long-read sequencing library was prepared using the ONT SQK-NBD114.96 kit, and sequencing was performed on MinION and PromethION flow cells with R10.4.1 chemistries on MK1B and P2solo platforms, respectively [21, 22].

Long-read sequencing data from Nanopore were basecalled again using the Dorado base caller (v2.0.0) on POD5 files [23]. A high-accuracy base calling model (dna_r10.4.1_e8.2_400bps_hac@v4.3.0) was used [24]. Quality control of rebase-called reads was performed using NanoPlot (v1.47.1) [25]. The QC of the raw FASTQ files from Illumina was performed with FastQC [26] before and after trimming with Trimmomatic (v0.40) to remove low-quality bases and adapters. Long reads were assembled de novo with Flye (v2.9.6) to obtain an assembled FASTA file, which was corrected using trimmed short reads from Illumina *via* Pilon (v1.24) [27–29]. Prior to polishing the reads were aligned to the assembly with BWA-MEM [30] and sorted with SAMtools [31]. The quality of the assembly was assessed using CheckM2 (v1.1.0), which provided information on completeness and contamination, as well as other critical QC parameters [32]. Sequencing, assembly, and polishing statistics are given in Supplementary Table S1. The assembly and raw reads are deposited under BioProject PRJNA1534194 (Data availability).

### Phylogenetic and Taxonomic characterization

Taxonomic classification was done with the Type Strain Genome Server (TYGS) [33] (Supplementary Tables S2 and S3). Species delineation was determined based on d4 values at a 70% threshold, obtained by digital DNA-DNA hybridization values against the closest type strains, as d4 ignores the total genome length and only takes into consideration the high-scoring segment pairs (HSPs) from genome-based distance phylogeny, which prevents deflation in dDDH scores due to plasmids, extrachromosomal elements, and evolutionary genome reduction. A genome-based distance phylogeny approach using TYGS, FastME [34], and 100 pseudo-bootstrap replicates was used to generate a whole-genome phylogeny tree, which was uploaded to iTOL [35] for annotation and visualization. Average Nucleotide Identity between genomes was calculated using FastANI v1.34 [36] (Supplementary Table S4).

### Genome Annotation and Functional Characterization

Bakta (v1.12.0) was used to annotate the polished assembly against the full database v6.0 [37]. The Clusters of Orthologous Groups categories and KEGG pathways were identified using eggNOG-mapper (v2.1.13) against the eggNOG v5.0 database [38]. Secondary metabolite gene clusters were identified using antiSMASH (v8.0.4) [39] with the taxon set to bacteria and detection strictness set to relaxed to identify partial clusters, with the following modules enabled: KnownClusterBlast (MIBiG 4.0 database), ClusterBlast, and SubclusterBlast. Functional annotation of BGCs was done using pfam [40], TIGRFAM [41], and Transcription factor binding site algorithms [42]. BiG-SCAPE v2.0.3 [43] was used to cluster BGCs into gene cluster families using a specified similarity cutoff of 0.3 in GLOCAL alignment mode, and the resulting clusters were later visualized in Cytoscape 3.10 [44]. Identification of carbohydrate-active enzymes (CAZymes) and substrate predictions were performed using run_dbCAN (v4.1.4) at default thresholds, where the hits were given by three tools, dbCAN_hmm, dbCAN_sub, and diamond, and the hits supported by two tools were retained [45]. Common plant growth-promoting traits were identified based on the outputs of the above three tools, namely Bakta, eggNOG-mapper, and antiSMASH, where the hits were retained only when at least two of the three tools agreed, and the gene coordinates and product were taken from Bakta. Plasmids and proviruses were predicted using geNomad (v1.12.0) equipped with database v1.9 [46].

### AntiViral Defense Systems in *S. nigra* pangenome

All the *S. nigra* genomes were processed through Prokka (v1.15.6) prior to analysis [47]. The resulting protein set was used as input for DefenseFinder, which ensured consistent gene calling across all the genomes. DefenseFinder (v3.0.0) was used to identify anti-phage defense systems in the *S. nigra* AA449 proteome and to compare them *with other S. nigra* genomes [48, 49]. Co-localization of system components, along with genetic organization rules, is combined with HMM profile search to detect defense systems using defense-finder-models and Casfinder databases, both version 3.1.0. Default parameters were used, and only complete systems were retained. The effect of genome fragmentation on defense system counts was assessed using the --preserve-raw flag in another run that retains candidates rejected by the system-completeness rule. The rejected candidates were also classified by their distance from the contig ends (≤5 genes from either end). All 40 *S. nigra* genomes were analyzed using geNomad to assess the association between defense systems and mobile elements, including viruses and plasmids. The prophage and plasmid predictions were joined to Defensefinder genes by contig and coordinates. The criterion for a mobile-associated defense gene was its presence on a predicted plasmid-like contig or within a predicted prophage; systems on the same contig within 10 kb of each other were treated as a defense island. The defense gene enrichment on plasmid-like contigs was assessed by assigning the defense gene hit-ids given by Defensefinder to their contig’s from the Prokka GFF files. The contig numbers assigned to plasmid-like contigs by geNomad were in the same sequence as in Prokka GFF files, verified by contig length. Two-sided Fisher’s exact test was used to check enrichment on gene to gene basis using 2 × 2 contingency table of all 286,485 predicted coding sequences; odds ratios are reported with 95% confidence intervals.

### Comparative genomics and Pangenome analysis

Forty-seven assemblies of *S. nigra* were retrieved from the NCBI RefSeq database on 20th June 2026, representing all strains of this species in NCBI. Filtering of these assemblies was done by assessing their quality via CheckM2, and genomes were retained if they had > 95% completeness, < 5% contamination, and fewer than 200 contigs, followed by removal of similar genomes showing ≥ 99.99% ANI identity after FastANI analysis, which resulted in 39 genomes passing the filtering criteria and fit for further analysis (Supplementary Table S5).

The genomes were re-annotated with Prokka (v1.15.6) prior to comparison. Panaroo (v1.8.0) was used to construct the pangenome in moderate mode. Initial protein clustering was executed using CD-HIT [50] with a strict protein sequence similarity threshold of 98%, followed by resolution and merging of fragmented genes using Panaroo’s default graph-based network algorithms. Gene families were assigned to four categories based on their occurrence in genomes: core (≥ 99% of genomes, 40/40), soft core (95–99%,38-39/40), shell (15–95%, 6-37/40), and cloud (< 15%, 1-5/40) [51]. Because a strict core is sensitive to a single missing gene in draft assemblies, the conservation was compared at three thresholds, and the conclusions remain unchanged when the core and soft-core families (present in ≥ 38/40 genomes, ≥ 95%) are pooled; they also remain unchanged when the core threshold is set at 100% (40/40) or relaxed to 90% (≥ 36/40) (Supplementary Table S6). Rarefaction was performed over 100 random genome orderings. Heaps’ law was fitted as n = κN^γ to the mean pangenome size curve, and the Tettelin decay model new (N) = κN^(−α) to the mean new-family curve [52]. The Prokka protein FASTA files were used as inputs for dbCAN and Defensefinder, whereas the Prokka GenBank files were used as inputs for antiSMASH. Consistent locus tags across all the datasets of 40 genomes allowed the use of Panaroo’s locus tags in the presence/absence table to assign CAZymes, biosynthetic gene clusters, and defense systems to their gene family, which was later divided into core, soft-core, shell, and cloud based on the presence of the gene in that family across 40 genomes. The enrichment or depletion of the three repertoires in a specific portion of the pangenome was tested against the null model of Panaroo gene families (n=14,934). A distribution of 10,000 randomly drawn, size-matched sets of gene families was used to compare against the observed number of conserved gene families for each repertoire. A chi-square test across the four partitions and Fisher’s exact test (conserved versus accessory), with odds ratios and 95% confidence intervals, were performed to assess enrichment.

### Phylogenetic signal of functional repertoires

Panaroo’s core genome alignment of 40 genomes was used to generate a maximum-likelihood tree, from a MAFFT alignment [53] using IQ-TREE (v3.1.4) [54]. The best-fit substitution model selected by ModelFinder [55] under the Bayesian Information Criterion was GTR+F+R4. Branch support was assessed with 1,000 ultrafast bootstrap replicates [56] (random seed 12345), and pairwise distances were extracted. A binary presence/absence matrix was created for 40 genomes representing all three repertoires, namely CAZyme families (n = 116), BGC families (n = 58), and defense system subtypes (n = 72), and converted to Jaccard distance using the vegan package in R [57]. For BGCs within a family, the BiG-SCAPE distance was calculated for each pair of genomes. Spearman Mantel test (780 genome pairs, 9,999 permutations) was run on each repertoire’s distance matrix and patristic matrix.

## Results

### Genome Assembly and Taxonomic Identification

The hybrid assembly of *S. nigra* AA449, using long reads from nanopore and short reads from Illumina, yielded a genome size of 7,953,108 bp and a GC content of 71.86% (Supplementary Fig. S1). The assembly comprised two contigs (CheckM2 estimated 100% completeness and 0% contamination) encoding 7,148 coding sequences (CDSs), 74 tRNAs, and 18 rRNAs. The chromosome carried ∼40 kb terminal inverted repeats (98.9% identity), consistent with a linear *Streptomyces* chromosome. The second contig (77,854 bp, 69.45% GC) was classified as plasmid-like by geNomad; however, no *oriC* was found. Pairwise dDDH of *S. nigra* AA449 against type strains classified the isolate as *S. nigra,* as its genome had 87.5% d0 and 75.3% d4 values against *S. nigra* strain 452^T,^ well above the bacterial species delineation threshold of 70% (Fig. 1a; Supplementary Tables S2 and S3). Furthermore, ANI values of AA449 against 39 publicly available *S. nigra* strains exceeded 98% similarity for 33 genomes, further strengthening assignment of AA449 to *S. nigra* (Fig. 1b; Supplementary Table S4). For comparative genomic analysis, 39 of 47 assemblies met the filtering criteria and were retained. GCF_042325165.1 had an ANI of less than 95% with the rest of the *S. nigra* genomes; GCF_053586875.1, GCF_053600975.1, GCF_040684395.1, GCF_042728505.1, and GCF_042672535.1 were excluded based on contig number being over 200. Two genomes, GCF_055562055.1 and GCF_044747685.1, were nearly identical (ANI >=99.99%) to two other genomes, resulting in their exclusion (Supplementary Table S5).

**Fig. 1.**
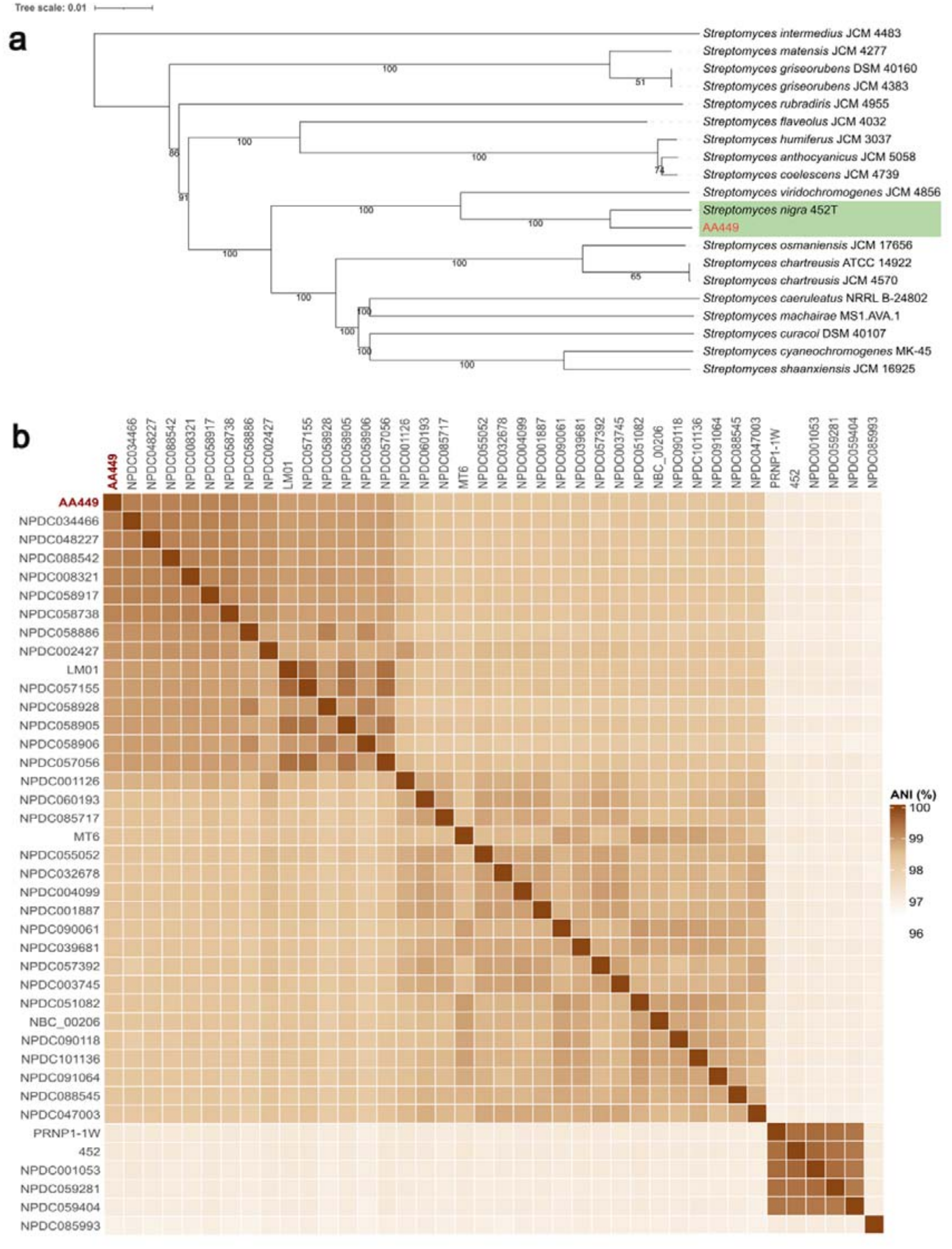
Whole-genome phylogeny placing isolate AA449 within *Streptomyces* and Average nucleotide identity across 40 *S. nigra* genomes. a. Genome-based distance phylogeny was inferred by TYGS using FastME with 100 pseudo-bootstrap replicates and visualized in iTOL. Node labels give pseudo-bootstrap support. *S. nigra* AA449 (red) forms a well-supported clade with *S. nigra* 452^T^ (shaded), consistent with the dDDH values in Supplementary Tables S2 and S3. The scale bar indicates substitutions per site **b.** Pairwise ANI was calculated using FastANI v1.34 and presented as a symmetric matrix; darker cells indicate higher ANI. *S. nigra* AA449 is highlighted in red. All comparisons exceed the 95% species threshold, and 33 of 39 genomes share above 98% identity with *S. nigra* AA449

### Functional Annotation (COG & KEGG categories, CAZymes & Plant growth promoting traits)

Functional profiling of *S. nigra* AA449 via eggNOG-mapper revealed a rich repertoire of proteins with regulatory and catabolic functions. Of 7,023 CDS, 6,111 (87.0%) received a COG category, giving 6,787 gene–category assignments (Supplementary Table S7); the percentages below are of 6,111 COG-assigned genes, with multiple categories counted under each. Apart from the Function unknown (S) Cluster of Orthologous Groups (COG) category with 1128 assignments (18.5%), the genome is enriched with transcriptional regulators and sigma factors as well as components of the transcription machinery (Category K:850 genes; 13.9%), amino acid transport/metabolism (Category E: 619 genes; 10.1%), carbohydrate metabolism (Category G: 613 genes; 10.0%), and signal transduction mechanisms (Category T: 463 genes; 7.6%). ABC transporters (182 genes) comprised the major category in KEGG pathways, followed by carbon metabolism (180 genes) and biosynthesis of amino acids (153 genes), along with 98 genes for quorum sensing, showing substantial capacity in nutrient acquisition and environmental sensing (Supplementary Fig. S2) [58, 59].

dbCAN assigned 270 genes to 103 CAZyme families, with 327 carbohydrate-binding and catalytic domains (Figure 2a; Supplementary Table S8). Of these, 185 domains (56.6%) belong to the degradative classes (glycoside hydrolases 144, carbohydrate esterases 18, auxiliary activities 18, polysaccharide lyases 5), 68 (20.8%) are carbohydrate-binding modules, and 74 (22.6%) are glycosyltransferases. The glycosyltransferases are biosynthetic and are led by 32 GT2 and 18 GT4 proteins, followed by the carbohydrate-binding module CBM13 (15) and the carbohydrate esterase CE4 (10). The 144 glycoside hydrolase domains belonged to 57 families: GH13 (18 domains in 17 genes), GH23 (9), GH18 (8), GH2 (6), GH15 (6), GH1 (5), GH3 (5), and GH16 (5). Plant-derived polysaccharides, namely xylan (21 families), α-glucan (15), β-glucan (12), cellulose (9), lignin (4), and arabinan (3), were the major part of the substrate prediction, with some families assigned to host glycans (15) and to peptidoglycan (4) (Fig. 2b). *S. nigra* AA449 also had a smaller set of families with a potential role in fungal cell wall degradation; this comprised 9 families predicted to act on chitin and 2 on chitosan, including the chitinolytic machinery GH18 and GH19 chitinases with GH20 (β-N-acetylhexosaminidases), the lytic polysaccharide monooxygenase family AA10 and the oxidoreductase families AA3 and AA7. Chitinase production, together with siderophore production and β-glucanase activity, is indicative of traits commonly associated with putative fungal antagonism [60].

**Fig. 2.**
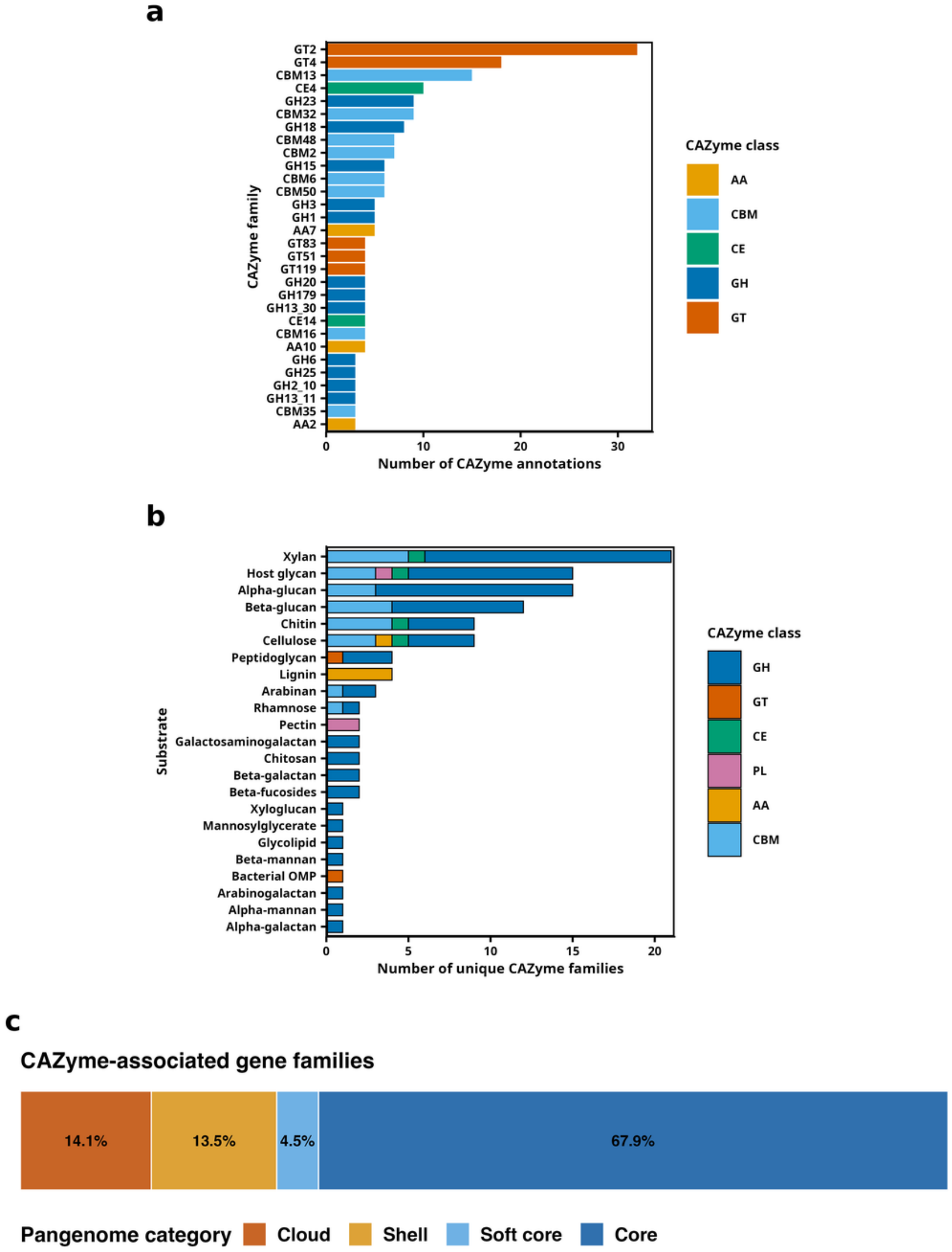
Carbohydrate-active enzyme repertoire of *S. nigra* AA449 and species-wide prevalence of CAZymes. **a.** Predicted CAZyme families of *S. nigra* AA449 by dbCAN**. b.** dbCAN’s substrate predictions for isolate AA449. **c.** Carbohydrate-active enzyme predictions by dbCAN mapped to the Panaroo’s gene presence-absence matrix to establish the core (40 genomes), soft core (38-39 genomes), shell (6-37 genomes), and cloud (1-5 genomes).

Functional annotations from various tools were combined to predict the common plant growth-promoting traits usually reported for soil bacteria in the literature. Genome mining identified 60 genes with putative associations with plant growth promotion, divided into 10 functional categories (Supplementary Table S9). Two genes were annotated as ACC deaminase (HANEEN_06195 and HANEEN_04729), whereas multiple genes were associated with phosphate. Metabolic functions were identified, comprising 10 genes involved in phosphate uptake and polyphosphate metabolism (*phoU, phoH, ppX, and ppA*) and 4 alkaline phosphatase (*phoD*) genes associated with organic phosphate mineralization. Siderophores with iron-acquisition properties were supported by four antiSMASH regions 1.2, 1.6, 1.13, and 1.17 (HANEEN_00821, 00827, 02606–02609). Additionally, abiotic stress tolerance genes, namely *ectA-D*, region 4 from antiSMASH, representing the complete ectoine cluster, and eight trehalose-metabolism genes (*otsAB*, two copies of *treXS*, *treYZ*) and eight chitinase genes were found. Genes for nitrogen fixation and phytase were not detected. All these plant growth-promoting traits reflect only the isolate’s genomic potential; the corresponding phenotypes remain to be studied.

### The Pangenome of Streptomyces nigra

Panaroo resolved the 40 genomes into 14,934 gene families, of which 5,750 (38.5%) were core, present in at least 99% of genomes; 267 (1.8%) soft core; 1,533 (10.3%) shell; and 7,384 (49.4%) cloud (Fig. 3b; Supplementary Table S10). Fitting the cumulative pangenome curve to Heaps’ law (P(N) = κN^γ) by nonlinear least squares gave γ = 0.239 (R² = 0.989; 95% CI 0.200–0.276 across 1,000 random genome orderings). Fitting the newly added gene families to the Tettelin decay model (ΔP(N) = κN^(−α)) gave α = 0.564 (R² = 0.996), with an expected 100.7 new gene families contributed by the 40th genome. Both 0 < γ < 1 and α < 1 indicate an open pangenome (Fig. 3c&d). The accessory fraction is largely unannotated (82.3% of shell and cloud families), and 83.3% of gene families with mobility functions, which include transposases, integrases, recombinases, and conjugation-related genes, lie in the cloud portion of the pangenome.

**Fig. 3.**
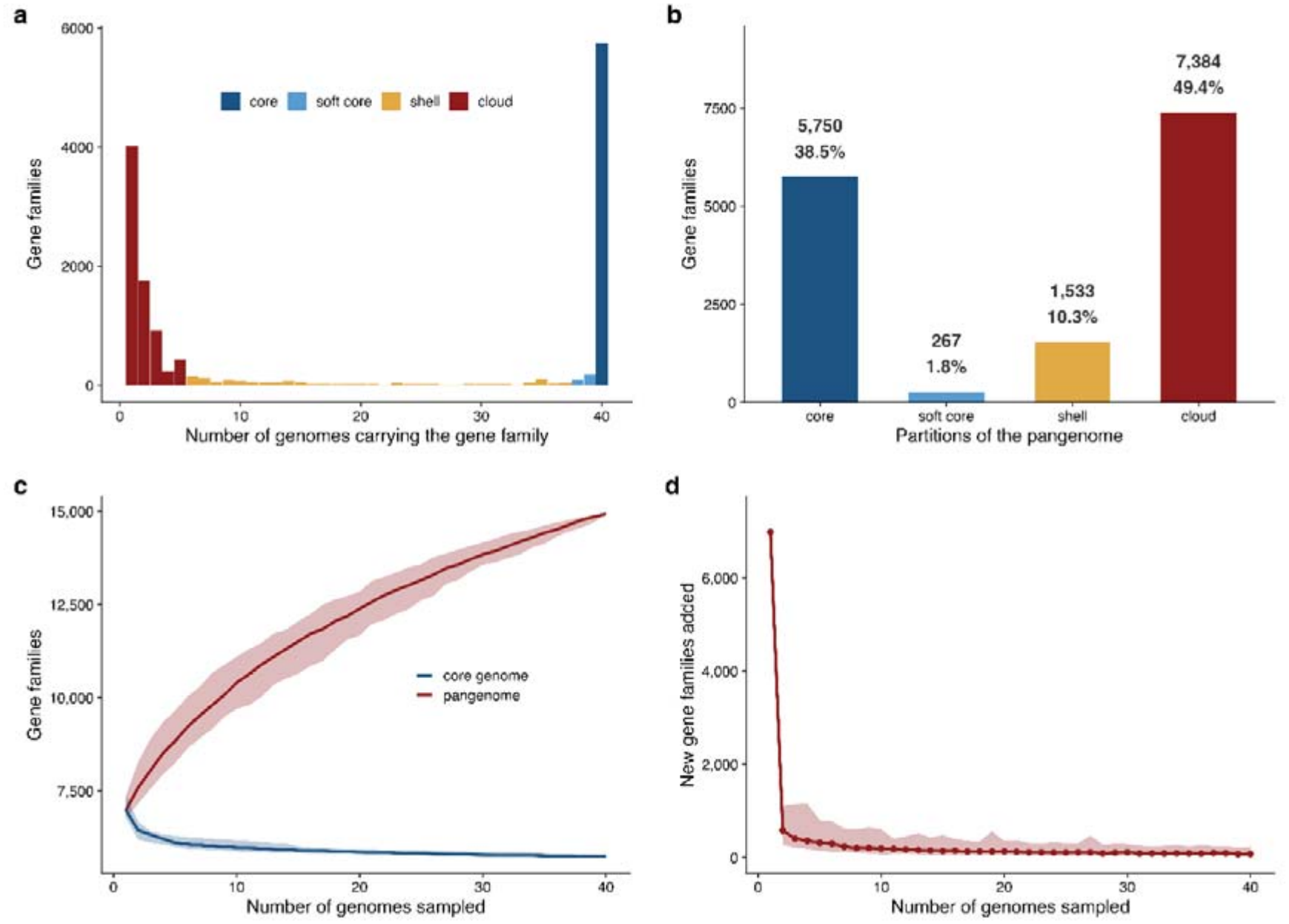
The *S. nigra* pangenome. Gene families were constructed with Panaroo v1.8.0 in moderate mode across 40 genomes. **a.** Gene family frequency spectrum, colored by pangenome partition. **b.** Partition sizes, with counts and percentages of the pangenome. **c.** Rarefaction of the pangenome and core genome; lines give the median of 100 random genome orderings and bands the 5–95% range. **d.** New gene families contributed by each additional genome. Partitions are defined as core (≥99% of genomes, 40/40), soft core (95– 99%,38-39/40), shell (15–95%, 6-37/40), and cloud (<15%, 1-5/40)

### Biosynthetic gene cluster distribution in *S. nigra* AA449 and the extent of conservation in *S. nigra*

antiSMASH identified 24 biosynthetic gene clusters (BGCs) in *S. nigra* AA449, all located on contig 1 and collectively occupying 732 kb (9.2%) of the genome (Table 2). The most abundant were the terpene clusters (six regions plus two precursors), followed by polyketide synthase (five regions) and RiPP-like clusters (four), then NI-siderophores (three), NRPS, melanin and butyrolactone (two each), and ectoine, furan and hydrogen cyanide (one each). Terpene synthase and γ-butyrolactone component are called together for region 1.16 as a hybrid region, its MIBiG match corresponds to the γ-butyrolactone component, whereas the terpene component is a germacradienol/geosmin synthase (AA449_05479, Panaroo family cyc2) that is present in all 40 genomes, with a second copy in three of them. The largest cluster, a 79.2 kb T1PKS-NRPS hybrid, had no KnownClusterBlast match in MIBiG (Supplementary Fig. S3), along with nine other BGCs, whereas hits were found for fourteen of the 24 regions. These hits showed similarities to compounds with defined developmental and ecological roles rather than strain-specific metabolites. Coelichelin and desferrioxamine B/E are two well-studied siderophore systems; desferrioxamines are widely distributed in *Streptomyces* and are required for growth under iron-limited conditions [61]. Similarly, albaflavenone, a tricyclic sesquiterpene having antibacterial activity, has a conserved biosynthetic pathway across *Streptomyces* [62] ; γ-butyrolactones are compounds with a role in quorum sensing, which drive antimicrobial compound production and morphological differentiation among the bacterial population, consistent with 98 quorum sensing genes recovered in the KEGG analysis [58, 59]. Osmoprotectant and salt tolerance-conferring compound ectoine, an autoregulatory inhibitor of spore germination, and germicidin were also identified (Petersen et al. 1993; Talibart et al. 1994). Melanin and a type II polyketide spore pigment, and putative kinamycin, aborycin, and informatipeptin showing low-confidence hits with MIBiG biosynthetic gene clusters.

**Table 1.**
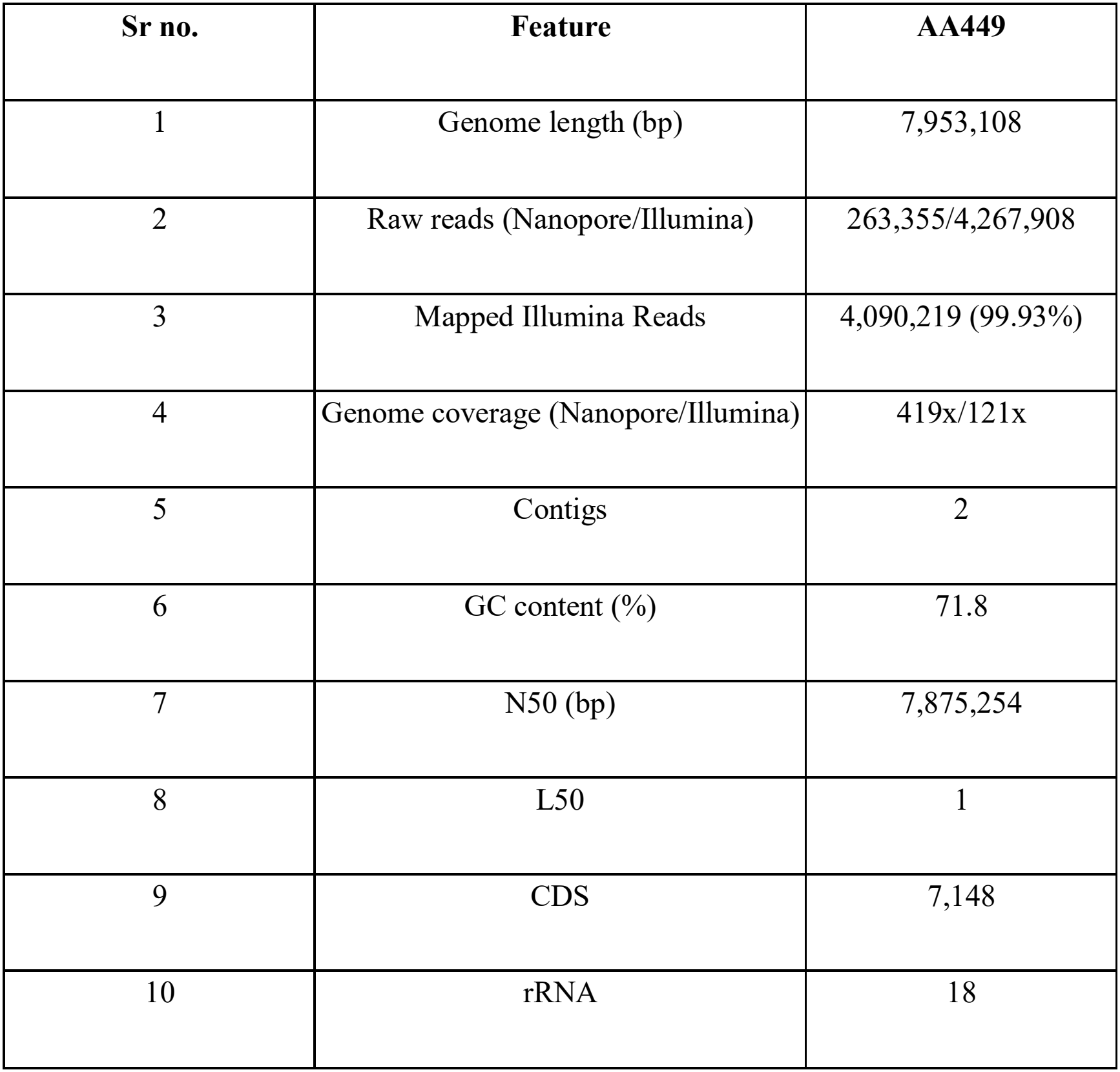
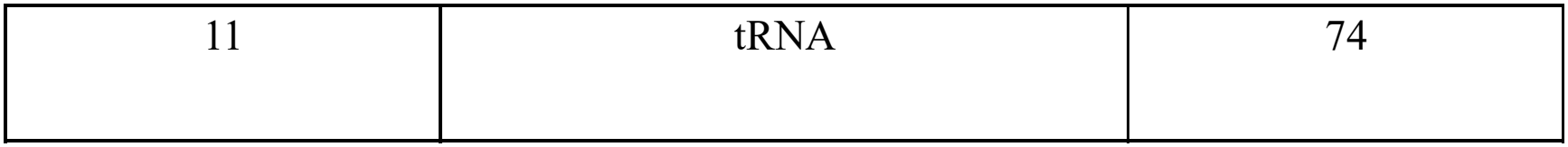
Assembly and annotation statistics for *S. nigra* AA449. GenBank accession JCESQA000000000; BioSample SAMN63434870.

| **Sr no.** | **Feature** | **AA449** |
|---|---|---|
| 1 | Genome length (bp) | 7,953,108 |
| 2 | Raw reads (Nanopore/Illumina) | 263,355/4,267,908 |
| 3 | Mapped Illumina Reads | 4,090,219 (99.93%) |
| 4 | Genome coverage (Nanopore/Illumina) | 419x/121x |
| 5 | Contigs | 2 |
| 6 | GC content (%) | 71.8 |
| 7 | N50 (bp) | 7,875,254 |
| 8 | L50 | 1 |
| 9 | CDS | 7,148 |
| 10 | rRNA | 18 |
| 11 | tRNA | 74 |

**Table 2.** Biosynthetic gene clusters predicted in *S. nigra* AA449 by antiSMASH

| **Sr no.** | **Region** | **Type** | **From** | **To** | **Similarity Score** | **Most Similar Cluster** |
|---|---|---|---|---|---|---|
| **1** | 1.1 | Terpene | 837,214 | 858,980 |  |  |
| 2 | 1.2 | NRP-metallophore, NRPS | 888,919 | 947,307 | 1.02 | Coelichelin |
| 3 | 1.3 | Terpene | 1,503,246 | 1,524,271 |  |  |
| 4 | 1.4 | Ectoine | 1,805,185 | 1,815,583 | 0.85 | Ectoine |
| 5 | 1.5 | Melanin | 2,766,494 | 2,776,982 |  |  |
| 6 | 1.6 | NI-siderophore | 2,846,821 | 2,876,593 | 0.86 | Desferrioxamine B/desferrioxamine E |
| 7 | 1.7 | T2PKS, butyrolactone | 2,997,725 | 3,070,204 | 0.98 | Maduralactomycin A/maduralactomycin B/actinospirol A/actinospirol B |
| 8 | 1.8 | RiPP-like | 3,744,120 | 3,754,413 |  |  |
| 9 | 1.9 | Furan | 4,099,000 | 4,119,989 |  |  |
| 10 | 1.10 | Terpene | 5,088,440 | 5,109,453 | 0.85 | Albaflavenone |
| 11 | 1.11 | Terpene-precursor | 5,116,756 | 5,137,895 |  |  |
| 12 | 1.12 | T2PKS | 5,239,105 | 5,311,623 | 0.76 | Spore pigment |
| 13 | 1.13 | NI-siderophore | 5,736,161 | 5,766,026 | 0.54 | Kinamycin |
| 14 | 1.14 | RiPP-like, PKS-like | 5,839,727 | 5,883,669 |  |  |
| 15 | 1.15 | RiPP-like | 5,944,794 | 5,956,101 |  |  |
| 16 | 1.16 | Terpene (geosmin), butyrolactone | 5,990,717 | 6,012,879 | 0.99 | γ-butyrolactone |
| 17 | 1.17 | NI-siderophore | 6,141,046 | 6,172,162 |  |  |
| 18 | 1.18 | Hydrogen-cyanide | 6,474,289 | 6,487,171 | 0.54 | Aborycin |
| 19 | 1.19 | Terpene | 6,564,468 | 6,591,176 | 0.82 | Hopene |
| 20 | 1.20 | RiPP-like | 6,966,404 | 6,976,619 | 0.49 | Informatipeptin |
| 21 | 1.21 | Melanin, terpene-precursor | 7,016,339 | 7,041,276 | 0.61 | Melanin |
| 22 | 1.22 | T1PKS , NRPS | 7,076,941 | 7,156,179 |  |  |
| 23 | 1.23 | Terpene | 7,258,060 | 7,286,297 | 0.82 | Isorenieratene |
| 24 | 1.24 | T3PKS | 7,423,319 | 7,464,503 | 0.86 | Germicidin |

The same analysis was extended to 39 other *S. nigra* genomes to study similarities and differences in BGCs across strains and to establish the biosynthetic repertoire of *S. nigra*. On average 87% of the biosynthetic gene cluster genes of an individual genome lie in the core and soft-core portions of the pangenome (Supplementary Table S11). Across all 40 genomes, antiSMASH predicted 985 clusters, ranging from 22 to 29 per genome (median 24), with *S. nigra* AA449 having 24 clusters. Of the total 985 BGCs, 267 lay on contig edges; these mainly inflated orphan GCFs (16 of 58 edge-only, 10 singletons) (Fig. 4a; Supplementary Table S12). A total of 58 gene cluster families were formed through BiG-SCAPE clustering, with 21 families present in at least 38 of 40 genomes and 37 (63.8%) in 37 or fewer genomes; yet these 21 widely distributed families accounted for 85.6% of all clusters. Of the 21 gene cluster families, nine are cryptic, where their annotation is uncharacterized when compared against the MiBIG 4.0 database; eight of these nine are present in all 40 genomes (Fig. 5; Supplementary Table S13). The occurrence of BGCs, by class across the genomes, was in the following order from highest to lowest: unclassified, terpene, hybrid, polyketide synthase, siderophore, RiPP, and NRPS clusters. The cluster size of BGCs differed by class, with 11 kb for RiPP and unclassified clusters, 41 kb for PKS, 58 kb for NRPS, and 76 kb for PKS-NRPS hybrids.

**Fig. 4.**
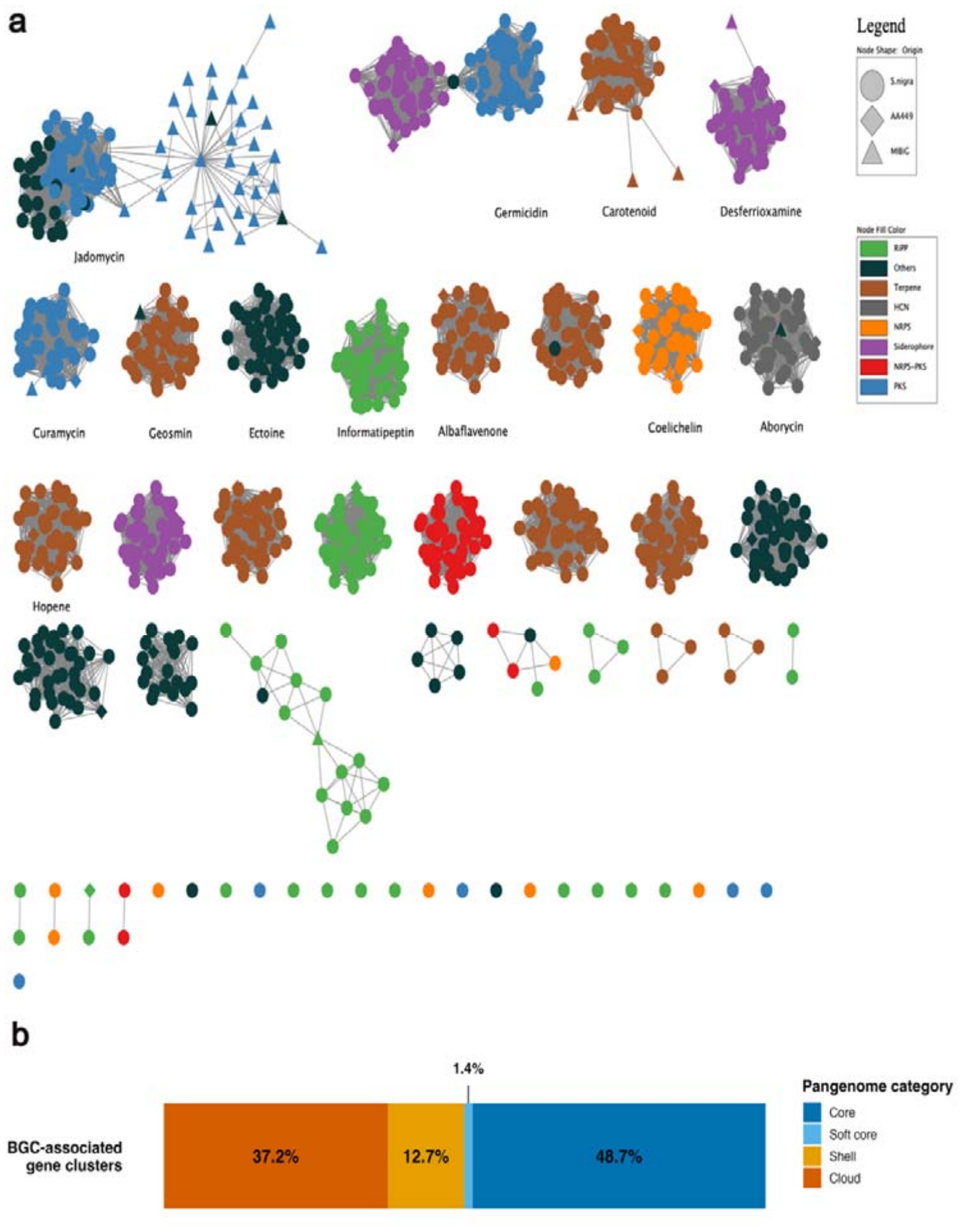
Gene cluster family network of *S. nigra* biosynthetic gene clusters and biosynthetic gene cluster-associated Panaroo gene families. a. All clusters from the 40 genomes were compared with MIBiG v4.0 reference clusters using BiG-SCAPE v2.0.3 and visualized in Cytoscape v3.10. Nodes are individual clusters; edges connect clusters below the 0.3 distance cutoff. Node fill gives the BiG-SCAPE product class, and node shape the source (Circle; *S. nigra*, Diamond; *S. nigra* AA449, Triangle; MIBiG reference). Families containing a characterized reference are labeled with the corresponding compound. **b.** The stacked bar plot represents the portion of Panaroo gene clusters associated with each gene within the biosynthetic gene cluster, divided into core, softcore, shell, and cloud

**Fig. 5.**
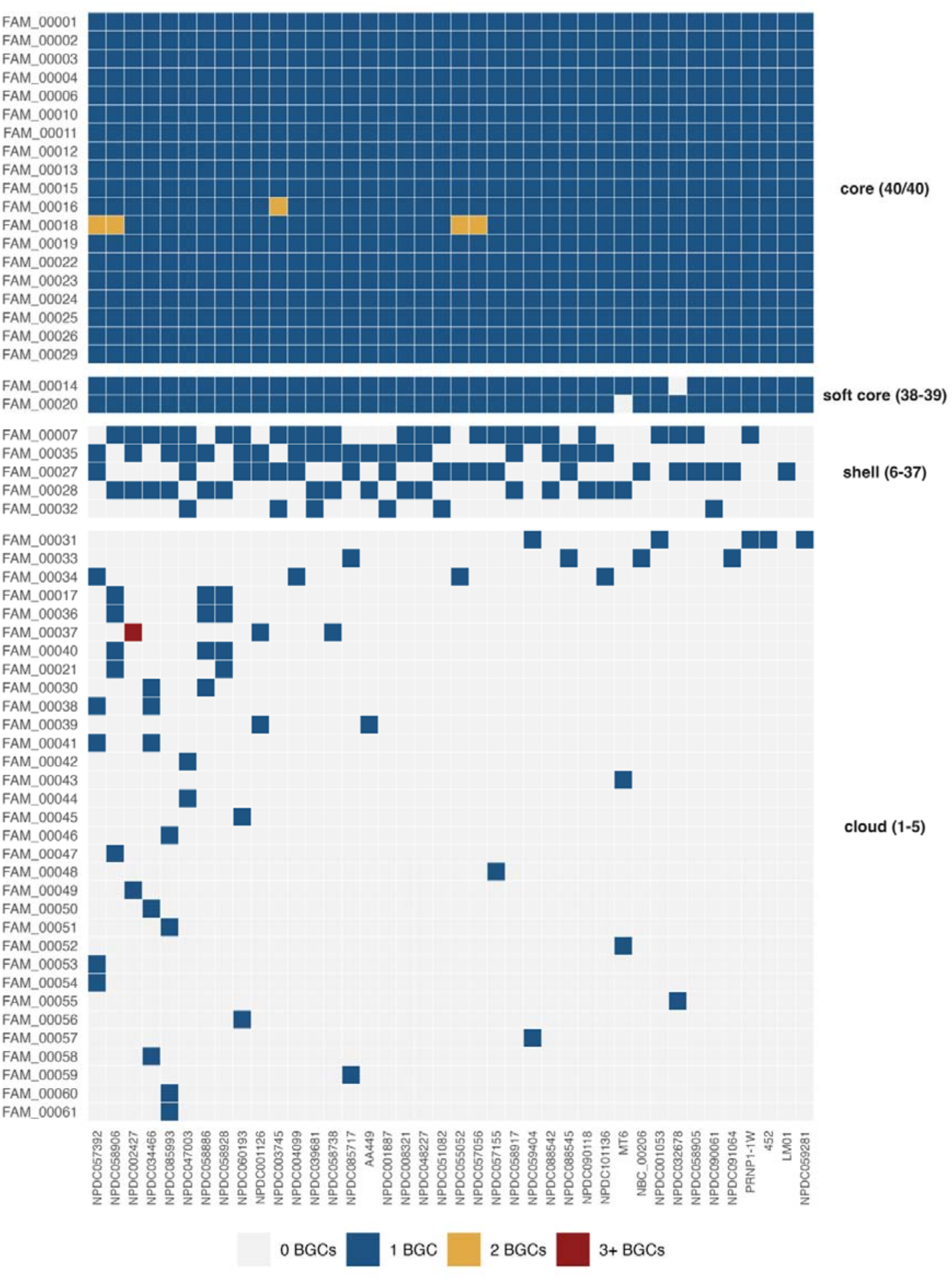
Heatmap of Biosynthetic Gene Clusters distributed across 58 BiG-SCAPE families in 40 *S. nigra* genomes. X & Y axes represent gene cluster families (GCFs) & *Streptomyces nigra* genomes with strain IDs, respectively. The white cells indicate absence of BGCs, blue indicates presence of 1 BGC, yellow indicates presence of 2 BGCs, and red indicates presence of 3+ BGCs. 19 GCFs are present in all 40 genomes, 2 GCFs are present in 38-39/40 genomes, 5 GCFs are present in 6-37/40 genomes, and 32 GCFs have BGCs present in 1-5 genomes, based on the number of genomes contributing at least one BGC to each family.

### Defense systems are strain-specific and form a major part of the accessory genome

*S. nigra* AA449’s antiphage defense systems comprise three copies of Druantia type IV, two of N6_RM_Type_I, and single copies of Gabija, Hachiman, MspJI, Other_Type_IV, VP1851, Avs3, and Avs7, making a total of 12 systems drawn from 9 subtypes (Fig. 6c). Contig 2 had three of the twelve systems, namely Avs7, MspJI, and one Druantia type IV. The absence of a CRISPR-Cas system was consistent with the annotation outputs, and no prophage was detected, indicating that large diversity of antiphage defense systems in *S. nigra* AA449 is independent of prophage prevalence.

**Fig. 6.**
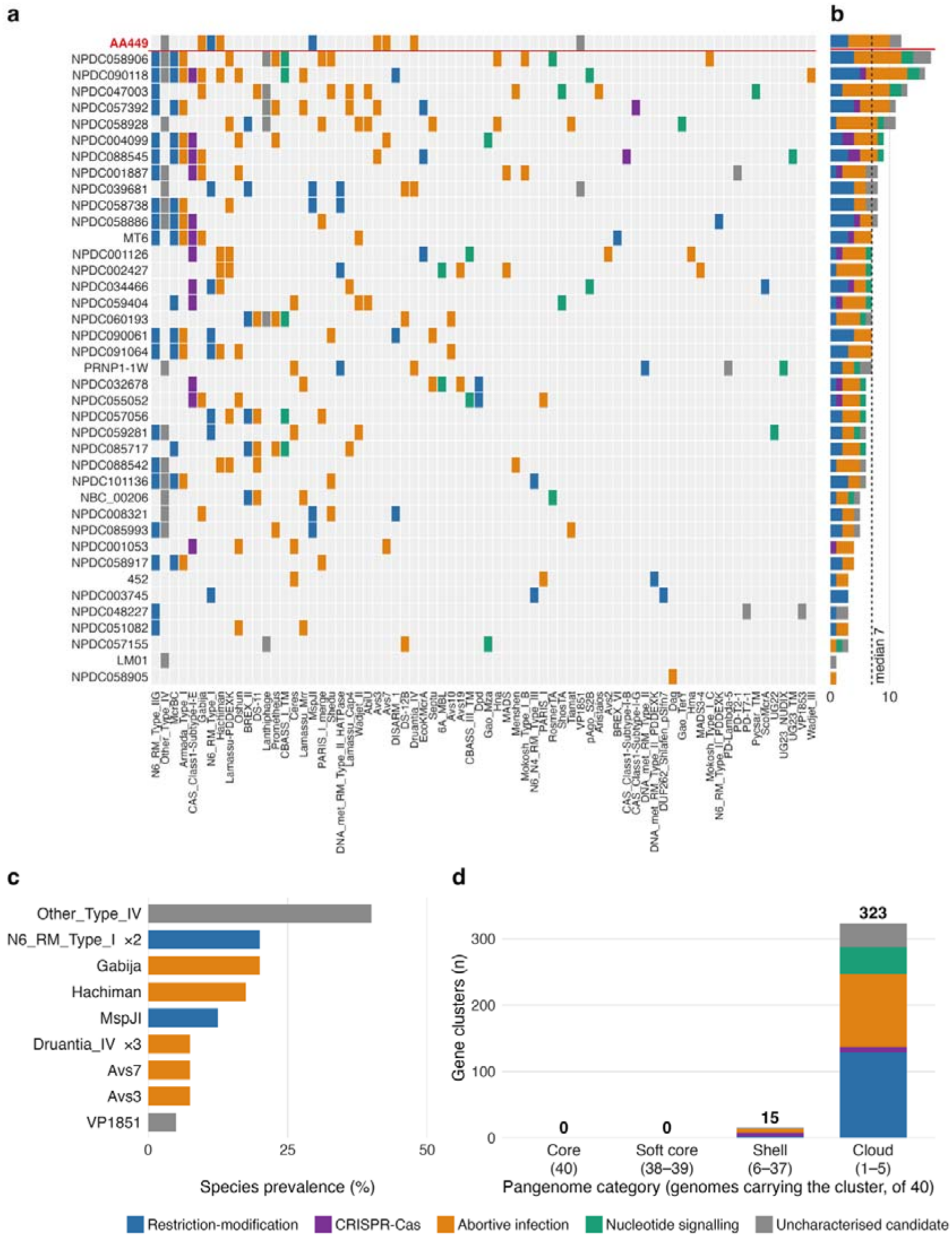
Antiphage defense systems across 40 *S. nigra* genomes and Panaroo gene family-associated defense systems. **a.** Presence/absence of each defense subtype, with subtypes ordered by prevalence and genomes by total system count; cells are colored by mechanism class, and pale grey indicates absence. *S. nigra* AA449 is labeled in red. **b.** Defense systems per genome, stacked by mechanism class, in the same genome order as **a;** the dashed line marks the cohort median. **c.** The defense systems of *S. nigra* AA449, plotted against their prevalence in the species; multi-copy subtypes are marked with the copy number. **d.** Panaroo gene families (338) associated with defense system genes across 40 genomes, classified into core, softcore, shell, and cloud based on prevalence (0 core, 0 softcore, 15 shell, 323 cloud).

DefenseFinder identified 275 defense systems across the 40 genomes, assigned to 54 types and 72 subtypes (Fig. 6a; Supplementary Table S14). Seventeen-fold variation was observed in system counts among the genomes, from 1 to 17 (median 7, IQR 5–8; Fig. 6b). After normalization for genome size, densities ranged from 0.13 to 1.99 systems/Mb (Supplementary Table S5). Of the 72 subtypes, 24 (33.3%) were confined to a single genome, and 58 (80.6%) were found in five or fewer genomes, accounting for 128 (46.5%) of the 275 total systems detected. The most common subtype was N6_RM_Type_IIG, which occurred in 19 of 40 genomes (47.5%). Roughly 46.2% of antiphage defense systems across the *S. nigra* strains belonged mechanistically to abortive infection and related systems, followed by restriction-modification (29.5%) and nucleotide signalling systems, which accounted for 8.0%. Mechanistic characterization was lacking for 30 systems (10.9%). CRISPR-Cas (5.5%) was detected in only 13 of 40 genomes. Defense system type and subtype sets were unique to every genome (Supplementary Table S14). The Defensefinder rerun with the -preserve-raw flag reproduced 275 complete systems with identical gene content. Of 2,277 rejected candidates, 1,698 were single accessory-gene hits; 80 candidates contained no mandatory gene. 486 were partial systems, of which 455 lacked at least one mandatory gene, and 31 had all mandatory genes but too few genes overall. Of these partial systems, 43 lay within five genes of a contig end, and 443 were internal. The remaining 13 were rejected only because a gene forbidden by the model was present (Supplementary Table S15). No partial systems were split between contigs, indicating that defense system numbers were not influenced by genome fragmentation. A total of 338 plasmid-like contigs and 24 prophages were predicted by geNomad (Supplementary Tables S16 and S17). Table S18). Defence genes are enriched on plasmid-like contigs: 185 of 23,387 genes on plasmid-like contigs (0.791%) versus 454 of 263,098 chromosomal genes (0.173%), a 4.58-fold enrichment (Fisher’s exact test, OR = 4.61, 95% CI 3.86–5.49, *p* = 2.3 × 10 ³). No defense systems were found in prophages, but prophages covered only 0.29% of the sequence, so fewer than one system was expected.

### Mapping of various repertoires over Panaroo’s gene families

Mapping of the functional traits with the Panaroo matrix showed a graded conservation pattern, with the most conserved gene families associating with carbohydrate-active enzymes, around 72.4%, followed by 50.9% for biosynthetic gene clusters (genes labelled biosynthetic & biosynthetic-additional by antiSMASH) and none for defense systems (Fig. 2c, 4b and 6d). CAZyme content was similar across the 40 genomes, with 306-336 annotations from 98–107 families per genome (Supplementary Fig. S4). Mapping of repertoires linked 333 carbohydrate-active enzyme families, 220 BGC-associated, and 338 defense-associated families to the pangenome (Supplementary Table S19). Mapping was incomplete for all three repertoires, but sufficiently high (89.6–99.8%) to support the comparison. 99.8% of CAZyme genes (10,691 of 10,714) were assigned to the Panaroo gene family, followed by 99.1% of CDS in the antiSMASH GenBank files (24,119 of 24,344 across 1230 families), 98.9% of CDS labelled as biosynthetic and biosynthetic additional by antiSMASH (4,882 of 4,938 across 220 families) and 89.6% of defense component proteins (562 of 627) (Supplementary Table S11). Testing each repertoire against a null model of size-matched random sets of gene families confirmed the gradient observed in the prevalence of each repertoire in core, soft-core, shell, and cloud portions of the pangenome, in which enrichment of Panaroo-associated CAZyme and biosynthetic gene cluster families in the core and soft-core portions of the pangenome and depletion of Panaroo-associated defense system gene families was observed. CAZyme’s 241 of 333 (72.4%) were core or soft-core, compared with 134.1 (40.3%) expected from size-matched random sets (Fisher’s exact odds ratio 4.00, 95% CI 3.13–5.16; null-model BH-adjusted *p* = 0.00015) and BGC-associated gene families were modestly enriched, with 112 of 220 (50.9%) core or soft-core against 88.7 (40.3%) expected (Fisher’s exact odds ratio 1.55, 95% CI 1.17–2.04; null-model BH-adjusted *p* = 0.0002). In contrast, depletion of defense-associated gene families was observed, where none of the 338 families were core or soft-core, whereas 136.1 (40.3%) were expected (Fisher’s exact odds ratio 0, 95% CI 0-0.016; null-model BH-adjusted *p* = 0.00015) (Supplementary Table S20).

### Phylogenetic signal differs among repertoires

Moderate correlation was observed between CAZyme family composition and core genome phylogenetic distance (Mantel *r* = 0.594, BH-adjusted *p* = 0.0002; Fig. 7a; Supplementary Fig. S5), as was observed between within-family BGC distance and core genome phylogenetic distance (*r*=0.610, BH-adjusted *p* = 0.0002: Fig. 7b). On the contrary, a weak and non-significant correlation was observed between core-genome phylogenetic distance and BGC composition (Mantel *r* = 0.141, BH-adjusted *p* = 0.07; Fig. 7c) and defense system subtype composition (Mantel *r* = 0.099, BH-adjusted *p* = 0.082; Fig. 7d). Thus, similar CAZyme repertoire and gene sequence similarity of ‘BGCs’ within a family are observed for the genomes that are phylogenetically closer to one another, whereas the composition of BGCs and defense system subtypes is weakly related to the phylogeny of the genomes (Supplementary Tables S21–S25).

**Fig. 7.**
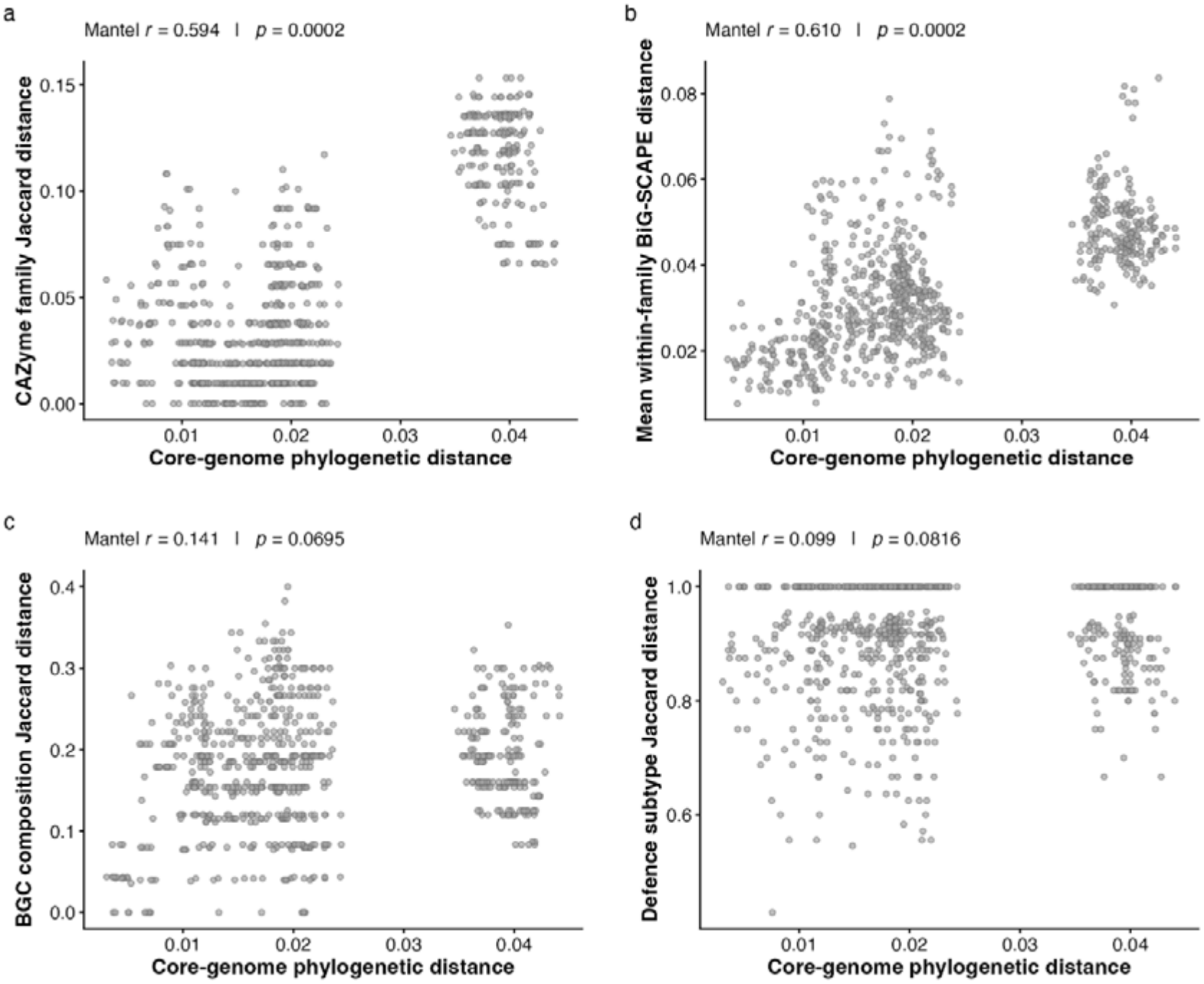
Relationship between core-genome phylogenetic distance and functional repertoire distance across 40 *S. nigra* genomes. Each point in the plot represents one of the 780 total genome pairs: **a.** CAZyme family Jaccard distance; **b.** Mean within-family BiG-SCAPE distance; **c.** BGC composition Jaccard distance; **d.** Defense system subtype Jaccard distance. Mantel r (Spearman) and permutation P (9,999 permutations) are shown above each panel.

## Discussion

We report a near-complete, high-quality hybrid assembly of *S. nigra* AA449 and use it to anchor a comparison across all publicly available genomes of the species. The extensive repertoire of carbohydrate-active enzymes predicted to target plant polysaccharides (xylan, cellulose) and fungal cell wall (chitin, β-glucan), coupled with siderophore production and a diverse immune repertoire, is indicative of adaptive machinery for rhizospheric root colonization through rapid nutrient sequestration and niche defense in a highly dynamic soil microbiome [63, 64]. The metabolic repertoire of *S. nigra,* especially the carbohydrate-active enzymes and biosynthetic gene clusters, is held together in the species core and is not a major part of the accessory genome [65], whereas the antiphage repertoire is a strain-specific attribute, as no two genomes carry identical sets of defense systems. *S. nigra* AA449 sits near the median of carbohydrate-active enzymes, plant growth-promoting traits, and biosynthetic gene cluster diversity and is distinctive mainly in the immune system repertoire that is variable in every strain.

*Streptomyces* are the most prolific producers of bioactive compounds, with many well-characterized compounds and a large fraction still unknown [66]. All the *S. nigra* genomes under study shared 19 gene cluster families, which is not an arbitrary set, and these families are found in different *Streptomyces* from different niches. Sukpanoa et al. 2024 reported ectoine, desferrioxamine B, albaflavenone, hopene, and informatipeptin among the nine clusters of *Streptomyces mahasarakhamensis*, an endophyte of jasmine rice; five of our ten named cluster families are found in a different species from a different region of the plant [67]. Germicidin and spore pigment families were present in 39 and 40 genomes, respectively. The function of these biosynthetic gene clusters could explain their recurrence across different species, hosts, and geographic locations, which allows their retention under selection: osmoprotection, iron acquisition, inhibition of premature spore germination, volatile signalling that mediates dispersal by soil arthropods, and γ-butyrolactone signaling in development linked to cell density [68, 69].

Comparative genomics reveals within-species conservation in secondary metabolism, as opposed to the diversity observed in genus-level models. The conservation, when observed across Panaroo’s gene families, shows a gradient from highly conserved CAZymes to moderately conserved biosynthetic gene clusters, and finally to completely strain-specific defense systems with no conservation. The carbohydrate-active enzyme repertoire, with 72.4% of Panaroo gene families in the core and soft-core portions of the pangenome, suggests a central role for carbohydrate utilization in lignocellulose-rich soil and rhizospheric niches, where every strain is expected to carry a baseline repertoire of CAZymes. There are differences between Panaroo and BiG-SCAPE views of BGC conservation. Panaroo groups genes by protein sequence similarity and reveals conservation patterns at the gene family level, whereas BiG-SCAPE measures the similarity between two clusters based on shared domain content, gene order, and domain sequence similarity, providing conservation at the cluster level. Of the 58 BiG-SCAPE families, 21 were present in at least 38 of 40 genomes, accounting for 85.6% of the 985 BGCs, whereas the other 37 families occurred in fewer genomes. Panaroo’s gene family association of biosynthetic gene cluster CDSs accounted for 50.9% of the core and soft-core partitions. The enrichment of biosynthetic gene cluster genes in individual genomes within the core and soft-core portions of the pangenome is consistent with BiG-SCAPE clustering of biosynthetic gene clusters across 40 genomes, indicating a conserved biosynthetic backbone with a long variable tail. The *S. nigra* cohort study shows greater conservation of certain classes of biosynthetic gene clusters, such as terpenes, siderophores, and melanin, than in others, such as NRPS and PKS, consistent with Otani et al. 2022, who reported that hyper-variable biosynthetic clusters drive species individuality [13]. The overwhelming number of shared gene clusters among the genomes of *S. nigra* associated with siderophore production, osmotic tolerance, and antimicrobial activity lies in the core and soft-core parts of the gene families in the pan-genome, which supports the findings of Mohite et al. 2025 showing long-term inheritance and retention of BGCs in *Streptomyces* [63]. A high level of conservation is observed even in gene cluster families that lack any characterized reference in the MIBiG database, with eight cryptic families conserved across all 40 genomes. An underlying critical ecological function can be linked to the abundance of these clusters across species rather than to recently acquired accessory elements [70, 71]. The terpene and siderophore biosynthetic gene cluster classes were dominant in the cryptic clusters; however, a 79.2 Kb T1PKS-NRPS hybrid lies in an uncharacterized cluster family and is highly conserved across strains. It carries an adenylation domain with a Stachelhaus sequence (DARSHGLINK), which shows a 70% (weak) Stachelhaus code match and a 50% 8 Å match to the nearest code DACSTGVINK(Gln) in the reference set of antiSMASH, so its substrate specificity cannot be predicted and remains to be determined experimentally [72].

The pan-defense system of *S. nigra* was entirely accessory, in contrast to the biosynthetic gene clusters, which were largely shared across strains [73]. Composition of CAZyme and within-family BGC genes tracked core-genome phylogeny, consistent with vertical inheritance, as a substantial portion of CAZyme and BGC Panaroo gene families was represented in the core and soft-core portions of the pangenome. This is not replicated in defense systems, as 80.6% of the defense repertoire is present in five or fewer genomes, similar to the numbers of Panaroo gene families associated with defense systems, where none of the 338 families were core or soft-core, 15 (4.4%) were shell, and 323 (95.6%) were cloud. Given the vast differences in the occurrence of these systems across strains, it can be inferred that the selective pressure governing their inheritance is fundamentally decoupled from the vertical inheritance that shapes the metabolic repertoire. The magnitude of variability across strains is consistent with rapid gene flux and may be driven by phage burden; however, the exact mechanism of the defense system functionality requires further study [74, 75].

## Conclusion

We report the genome of *S. nigra* AA449 isolated from soil, which has genetic traits similar to those of a bacterium capable of root colonization, phosphate uptake, and carbohydrate-active enzymes targeted towards plant lignocellulosic cell mass and fungal cell wall. Conservation of carbohydrate-active enzyme machinery in *S. nigra* is high and centered on the enzymes that act on xylan, α-glucan, cellulose, β-glucan, chitin and chitosan, peptidoglycan and lignin. Comparison with other publicly available *S. nigra* genomes revealed a conserved uncharacterized NRPS-T1PKS whose adenylation-domain substrate could not be predicted. An opposite trend was observed in two major systems with accessory functions, namely biosynthetic gene clusters and anti-phage defense systems: biosynthetic gene clusters were largely shared across strains of the species, whereas no two genomes shared the same defense system subtype combination, revealing a different mode of inheritance for these two systems. Conservation in secondary metabolism applies to biosynthetic gene clusters and, in part, to the individual genes within them; even though the vast majority of biosynthetic gene clusters are concentrated in a few core families, the Panaroo’s gene families show strain variation in clusters associated with specific classes. On the other hand, substantial variation in defense systems at the species level suggests that they are a major component of accessory genome diversity. Experimental validation of the genome characteristics can establish the functional pangenome of *S. nigra*.

## Acknowledgements

We thank the Director of CSIR-IGIB, Dr. Souvik Maiti, for his constant support. V.M. acknowledges the University Grants Commission (UGC) for a junior research fellowship. The authors thank Dr. Pratima Verma and Mr. Prashant for their help in strain isolation and genomic DNA extraction.

## Author Information Authors and Affiliations

CSIR-Institute of Genomics and Integrative Biology, New Delhi, India

Amit Maurya, Vishal Maurya and Rakesh Sharma

Academy of Scientific and Innovative Research (AcSIR), Ghaziabad, India

Vishal Maurya and Rakesh Sharma

## Contributions

**Author contributions: AM:** Conceptualization, Methodology, Investigation, Formal analysis, Data curation, Visualization, Writing : original draft. **VM:** Investigation, Validation, Writing: review & editing. **RS:** Research design, conceptualization, funding acquisition, supervision, data curation, investigation, writing: review and editing. All authors approved the final manuscript.

## Data Availability

The whole-genome assembly of *Streptomyces nigra* AA449 has been deposited in NCBI GenBank under BioProject PRJNA1534194, BioSample SAMN63434870, and accession JCESQA000000000. The raw sequencing reads are available in the NCBI Sequence Read Archive under SRX35385214 (Illumina) and SRX35385213 (Oxford Nanopore). Strain AA449 is deposited in the Microbial Type Culture Collection and Gene Bank (MTCC), CSIR-Institute of Microbial Technology, Chandigarh, India, under accession MTCC 14226. The *S. nigra* genomes used for comparison are publicly available in NCBI RefSeq; their accessions are listed in Supplementary Table S5.

## Declarations

Ethical approval and consent to participate

No human or animal data were involved in this study.

## Consent for publication

Not applicable.

## AI Declaration

During the preparation of this manuscript, the authors used Claude Opus 5 to improve grammar, clarity, and readability. The authors reviewed and edited the content as needed and take full responsibility for the final published manuscript.

