## Supplementary Figures for "Genome mining and pangenome analysis of the soil isolate *Streptomyces nigra* AA449 reveal a conserved species-wide metabolic repertoire and a strain-specific antiphage defense arsenal"

### Supplementary Figures S1 to S5

**Article title:** Genome mining and pangenome analysis of the soil isolate *Streptomyces nigra* AA449 reveal a conserved species-wide metabolic repertoire and a strain-specific antiphage defense arsenal


**Journal:** BMC Genomics



**Authors:** Amit Maurya, Vishal Maurya, Rakesh Sharma

**Corresponding author:** Rakesh Sharma, CSIR-Institute of Genomics and Integrative Biology, New Delhi 110025, India; Academy of Scientific and Innovative Research (AcSIR), Ghaziabad 201002, India. E-mail: rakesh.igib@csir.res.in


**Contents:** Supplementary Figs. S1–S5

### Supplementary Figures

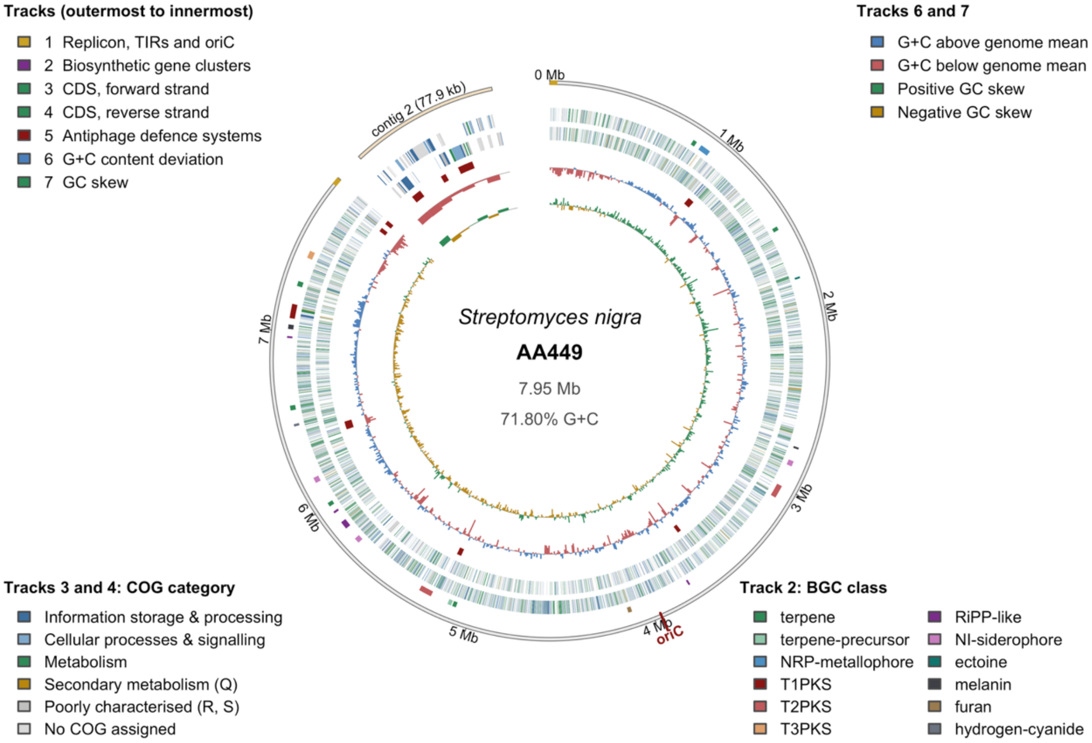


**Fig.S1 Circular map of the *S. nigra* AA449 genome.** Tracks from outermost to innermost: (1) replicon with terminal inverted repeats and origin of replication; (2) biosynthetic gene clusters, coloured by antiSMASH product class; (3, 4) protein-coding genes on the forward and reverse strands, coloured by COG category; (5) antiphage defence systems identified by DefenseFinder v3.0.0; (6) G+C content deviation from the genome mean; (7) GC skew. For tracks 6 and 7, values above the mean or with positive skew are green and those below the mean or with negative skew are gold. The 77.9 kb, contig_2 is drawn separately at the top left

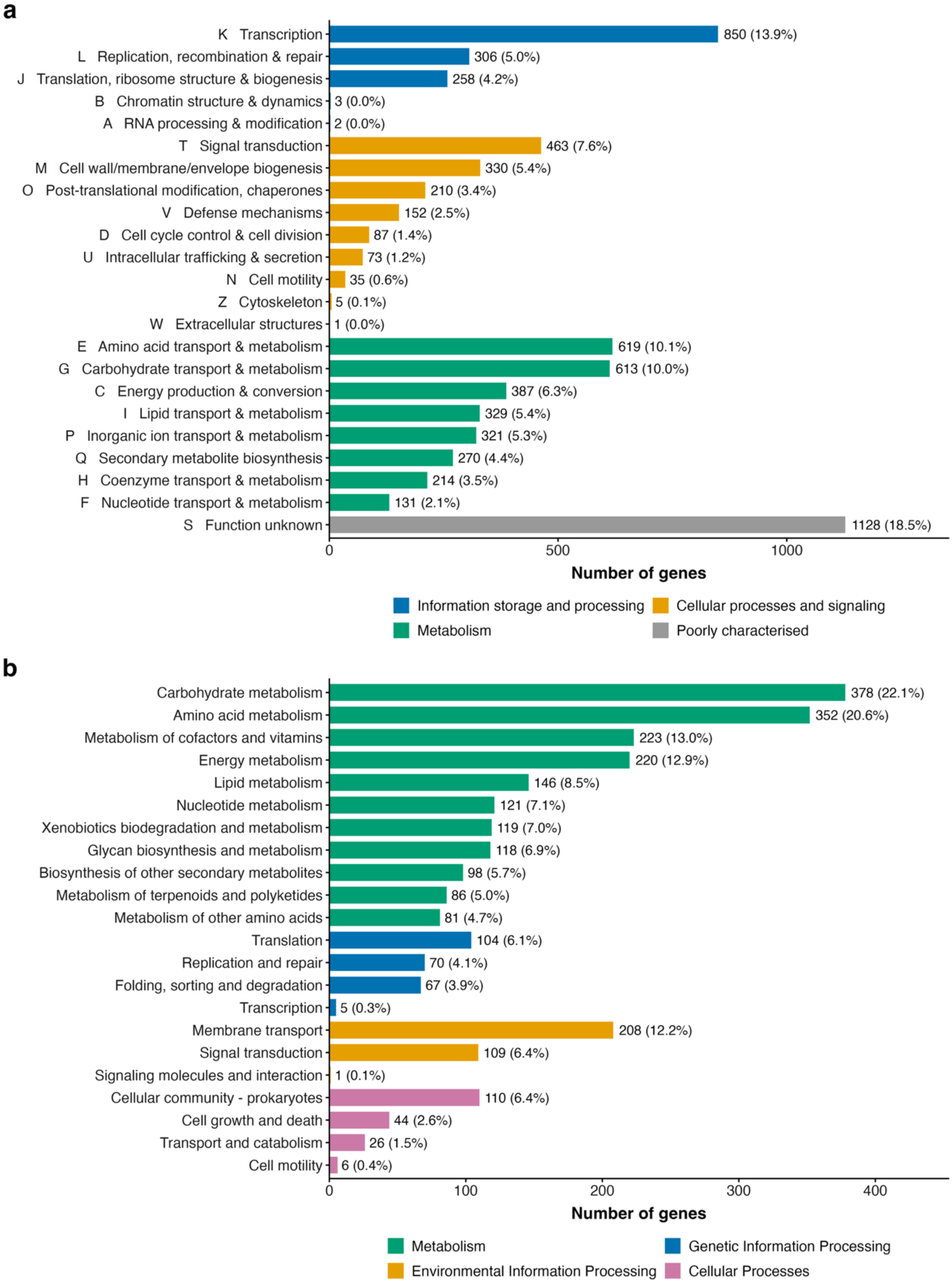


**Fig.S2 Functional classification of isolate AA449 under COG categories & KEGG pathways a.** COG functional categories assigned by eggNOG-mapper v2.1.13 against eggNOG v5.0; the individual bars indicate broad functional classes with percentages of total 6111 genes with a COG category **b.** KEGG pathways; bars are coloured by pathway class and labelled with gene counts

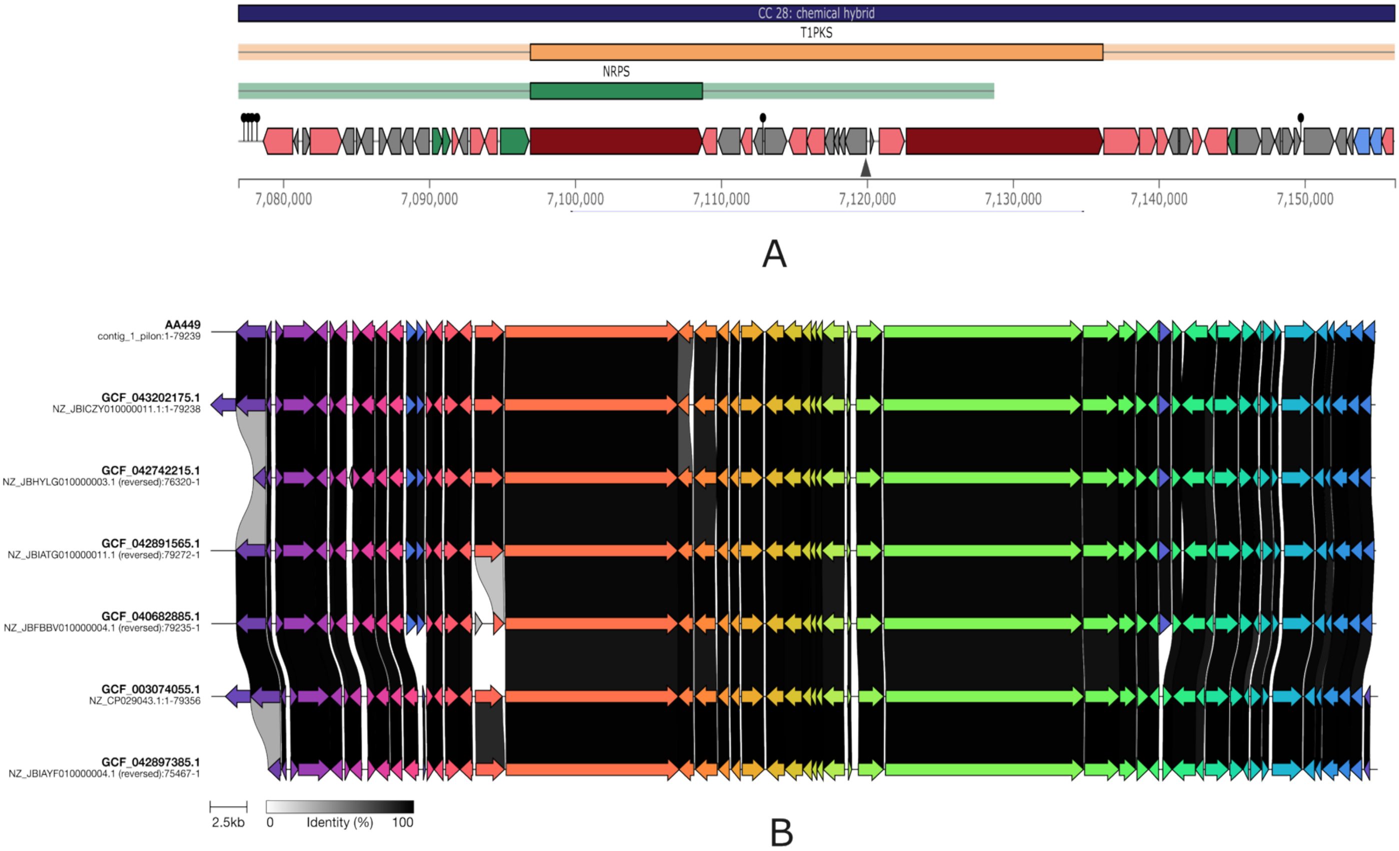



**Fig.S3 Genetic architecture and syntenic conservation of the 79.2-kb T1PKS-NRPS hybrid cluster a.** Biosynthetic gene cluster architecture in *Streptomyces nigra* AA449 (Region 1.22). Genes are colored by predicted function: core biosynthetic (red), additional biosynthetic (pink), transport-related (blue), and regulatory (green). The cluster contains an uncharacterized adenylation domain (DARSHGLINK) with unpredicted substrate and lacks significant sequence homology to any characterized MIBiG reference pathway **b.** Synteny conservation of BGC in *Streptomyces nigra*. AA449 and other six *Streptomyces nigra* genomes in the order of decreasing ANI identity with AA449 from top to bottom show highly conserved arrangement of genes within the T1PKS-NRPS cluster. Identity among the homologous regions are marked by greyscale blocks based on amino-acid identity

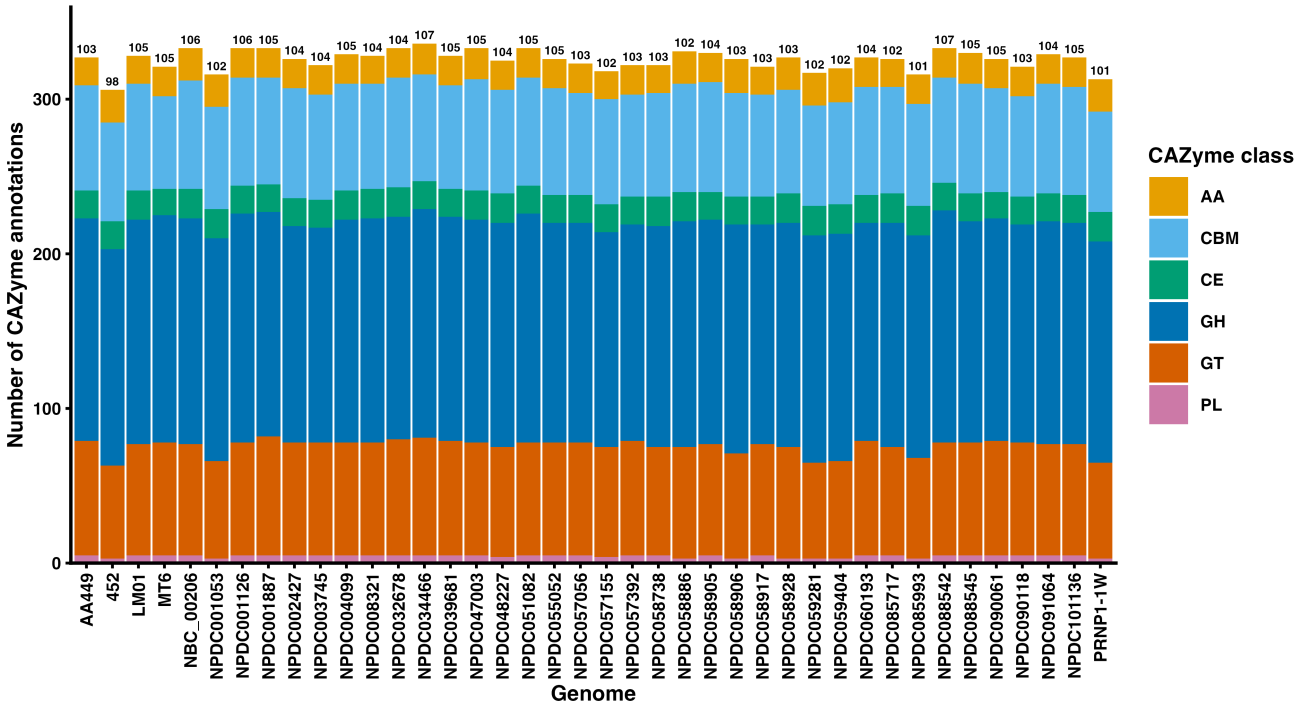


**Fig.S4** Carbohydrate active enzyme profile of 40 *Streptomyces nigra* genomes. The stacked bar plot indicates the total CAZyme annotations for a genome by dbCAN which are subdivided into different classes denoted by different colours. The number at the top of the bar denotes unique CAZyme families in a genome

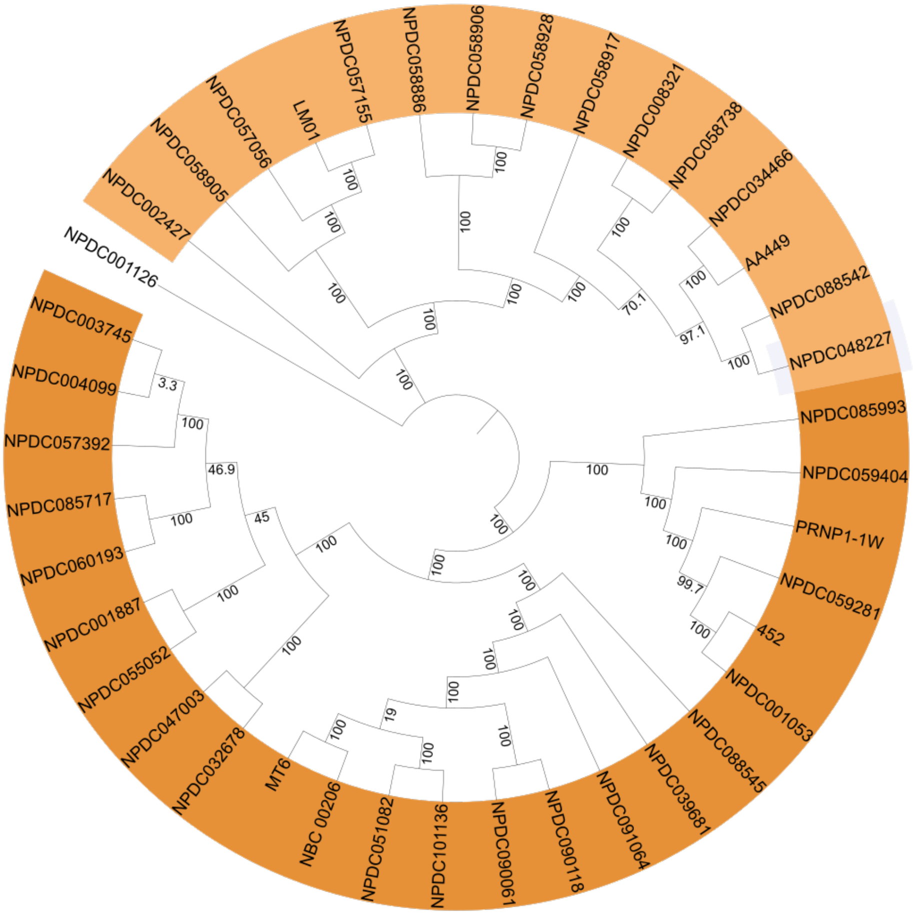


**Fig.S5** Maximum likelihood phylogeny of 40 *Streptomyces nigra* genomes based on core genome alignment from Panaroo made with IQ-TREE. The tree is drawn as cladogram, the branch lengths are not drawn to scale. The numbers at the nodes denote ultrafast bootstrap values (1000 replicates). The shading shows two major clades which includes light orange clade I (15 genomes including *S.nigra* AA449) and dark orange clade II (24 genomes) and one individual genome NPDC001126 forming a separate clade.
